# NIR-based direct wavefront sensing adaptive optics for deep tissue three-photon microscopy

**DOI:** 10.64898/2026.12.23.776353

**Authors:** Júlia Ferrer Ortas, Sebastian Hambura, Robert Prevedel

## Abstract

Direct wavefront-sensing enables fast adaptive optics (AO) correction in deep-tissue microscopy, yet tissue scattering limits conventional approaches to depths ~800 µm. Here, we introduce a near-infrared (NIR)-shifted direct AO method combining two-photon excited intravascular NIR guide star with a cooled InGaAs Shack-Hartmann wavefront sensor and third-harmonic-guided, vessel-targeted scanning. We achieve wavefront measurements down to 1.1 mm in the mouse brain *in vivo* within ~3 s, tenfold faster than existing deep-tissue AO methods, yielding 3- to 8-fold signal enhancements across the cortex and hippocampus.

## Introduction

Multiphoton microscopy is the gold standard for *in vivo* imaging in scattering tissues, owing to its intrinsic optical sectioning and reduced scattering at long excitation wavelengths. Whereas 2P microscopy is typically restricted to the upper ~500 µm of the mouse cortex ^1^, three-photon (3P) microscopy ^2–4^ exploits longer excitation wavelengths and higher-order nonlinear confinement to suppress out-of-focus background, enabling imaging beyond 1 mm and recently down to 2 mm ^5^. At these depths, however, sample-induced optical aberrations distort the focal volume, degrading spatial resolution and signal intensity while forcing higher excitation powers that increase the likelihood of photodamage. AO effectively counteracts these distortions ^6,7^ via two different approaches: in sensorless AO, an image-based metric is iteratively optimized without requiring exogenous guide stars ^8,9^. In 3P microscopy, where longer tissue paths accumulate stronger aberrations, it achieves ~8-fold signal improvements as deep as 1.4 mm^10–12^. Yet iterative optimization is slow (>30s), increases cumulative light exposure, and yields a very localized and metric-dependent estimate rather than a direct wavefront measurement that is representative of a larger spatial region. Related approaches that probe the aberrated focus interferometrically exist, namely direct focus sensing and shaping^13^ and three-photon F-SHARP^14^, however they measure the aberration at a single focal position and thus do not yield a wavefront integrated over an extended field of view or several extended regions.

Conversely, direct wavefront-sensing AO, typically paired with a Shack-Hartmann wavefront sensor (SHWS), captures the aberrations in a single shot with lower phototoxicity, as demonstrated in 2P microscopy^15,16^. However, direct sensing relies on ballistic emission from a guide star such as an exogenous vascularly injected dye. Because conventional guide stars emit at visible or short near-infrared wavelengths, tissue scattering strongly reduces the signal-to-noise ratio (SNR) of the SHWS spots beyond ~800 µm depths^15–17^, preventing direct AO in deep 3P imaging.

Here, we overcome this scattering limit using a near-infrared (NIR)-shifted direct AO scheme combining the NIR dye Lz1105^18^ as an intravascular guide star with a custom SHWS based on a cooled InGaAs camera. By using this architecture together with third-harmonic-generation (THG)-guided scanning, we can shorten acquisition ~16-fold compared to full-field scanning. This avoids prolonged exposure due to iterative optimisation, and thus extends the benefits of direct AO to 3P microscopy, enabling fast, single-shot wavefront measurements at larger tissue depths. We demonstrate reliable wavefront measurements down to 1.1 mm in the mouse brain in vivo with exposure times as short as 3 s, thereby achieving~10-fold faster aberration correction than recent direct or indirect AO methods obtaining comparable image improvements (~3- to 8-fold intensity increases). We also show that aberrations can be measured either locally or globally by integrating across different FOV sizes as large as 350 x 350 µm^2^, with a 100 × 100 µm^2^ area yielding the highest improvement.

To perform direct wavefront sensing *in vivo* (**Fig. 1**), mice implanted with a chronic cranial window were anesthetized and administered Lz1105 via retro-orbital injection (**Fig. 1a, Methods**). A primary beam at 1700 nm ensures two-photon excited fluorescence (2PEF) of the intravascular guide star even in deep brain layers (**Fig. 1b**). The resulting 1105 nm emission propagates to the SHWS with reduced scattering via descanned detection. Simultaneously, the third-harmonic generation (THG) signal is collected by a photomultiplier tube (PMT), visualizing the vasculature to identify guide-star-containing regions. Wavefront reconstruction (**Fig. 1c**) is performed using an algorithm adapted from Refs. ^16,17^ that dynamically restricts the pupil according to the SNR of individual sub-apertures (**Fig. 2** and **Methods**). Finally, the corresponding aberration correction is applied via a deformable mirror to the 1300 nm 3P imaging excitation beam (**Fig. 1d**).

**Fig. 1.**
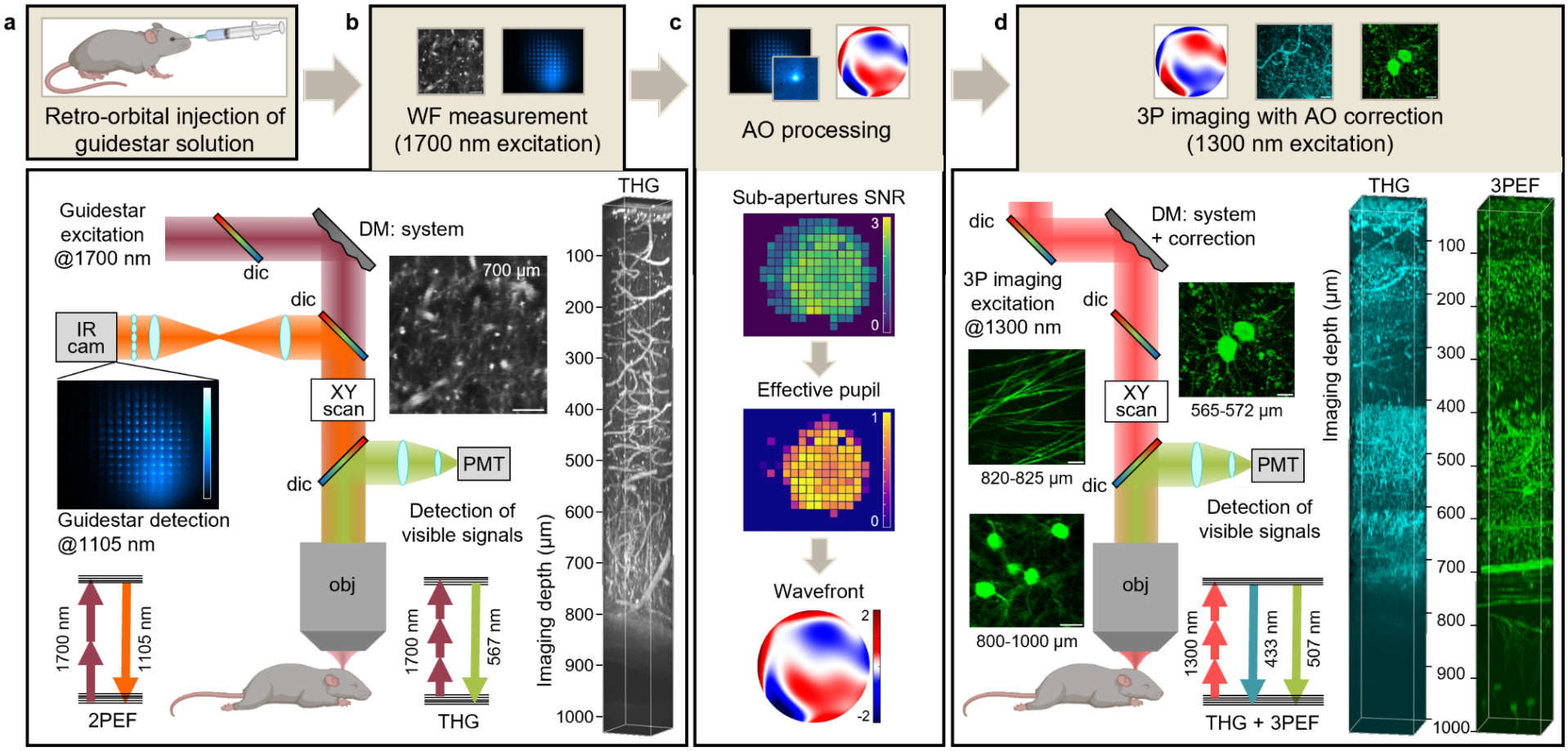
NIR-based direct adaptive optics (AO) workflow for deep-tissue three-photon (3P) microscopy in vivo. **a**, Retro-orbital injection of the NIR guide star to the anesthetised animal. **b**, 2PEF of the guide star at 1700 nm. The THG signal provides a vascular visualisation map, locating the regions from which the NIR signal at 1105 nm is emitted and then detected by the SHWS. **c**, Wavefront reconstruction pipeline from the SHWS measured image: Calculation of sub-apertures SNR, application of weights for wavefront reconstruction contribution and calculation of wavefront amplitude (μm). **d**, Deep-tissue 3P imaging with full AO correction (system + tissue aberration) at 1300 nm excitation. Examples at different imaging depths are shown: somas in the cortex (565-572 μm), myelin fibers in the corpus callosum (820-825 μm) and hippocampal CA1 cell bodies (800-1000 μm). Right: 3D volume reconstructions. Cyan: THG signal, Green: GFP signal. DM: Deformable mirror, dic: dichroic mirror, IR cam: IR camera, PMT: photomultiplier tube, obj: objective lens. Scale bars: 20 μm. See Methods for details.

**Fig. 2.**
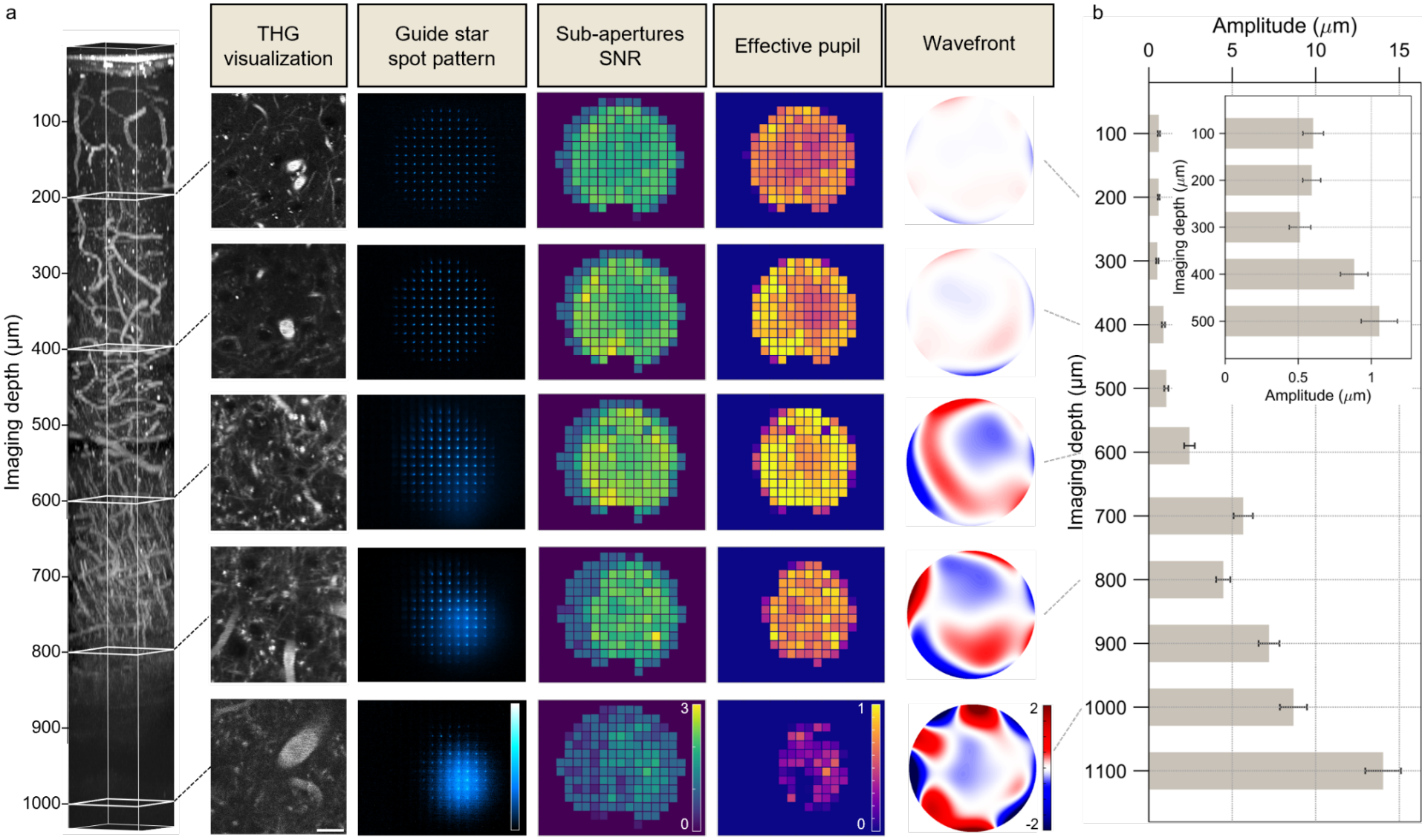
Depth-dependent wavefront sensing and aberration characterization across cortical and subcortical brain tissue in vivo. **a**, Direct wavefront measurements across imaging depths down to 1100 µm in the visual cortex and underlying white matter/hippocampus of a Thy1::GFP mouse. Left, 3D THG volume acquired at 1700 nm excitation illustrating vascular architecture down to 1000 µm depth. Columns from left to right show: x-y THG images corresponding to the scanned area for wavefront measurement (scale bar, 20 µm); SHWS spot patterns from the intravascular Lz1105 dye; sub-aperture SNR maps; normalized sub-aperture weighting maps defining the effective pupil; and reconstructed sample-induced wavefront aberrations across the first 30 Zernike modes (amplitude map in µm). Increasing tissue depth leads to stronger background scattering on the SHWS, reduced effective pupil area, and progressively larger wavefront distortions. **b**, Peak-to-valley wavefront aberration amplitude (µm) as a function of imaging depth from 100 to 1100 µm corresponding to the measurements in a, error bars represent root-mean-square (RMS) amplitude. Inset, magnified view of aberration amplitudes across superficial and mid-cortical depths (100–500 µm).

A central component of this setup is the custom NIR SHWS and guide star dye. To maximize spot SNR, we selected an InGaAs camera (see **Fig. S1a**,**b**) whose dark current, the dominant noise source in such detectors, drops below 300 e^−^ pixel^−1^ s^−1^ when water-cooled to −80 °C. Operating at this temperature substantially increases the measurement dynamic range (**Fig. S1c**,**d**). Critically, the NIR-shifted spectral properties of Lz1105 (see **Fig. S1b**,**e**) ensure increased ballistic photon return, while its 1105 nm emission narrows the spectral gap between aberration sensing and 3P excitation for imaging (1300nm).

We first evaluated the depth performance of our approach *in vivo* by acquiring Shack–Hartmann spot patterns at 100 µm intervals along a single cortical-to-hippocampal column (**Fig. 2**). To compensate for tissue attenuation and scattering at increasing depths, the excitation power and SHWS exposure time were increased accordingly. **Figure 2a** illustrates the wavefront-sensing pipeline across depth: three-dimensional THG reconstructions and planar images used to localize blood vessels, the corresponding guide-star spot patterns recorded on the SHWS, sub-aperture detection with associated SNR maps, SNR-thresholded effective pupil selection, and the reconstructed wavefronts (see Methods for further details). In our NIR-shifted configuration, scattering-induced degradation of spot SNR is substantially mitigated compared with shorter-wavelength direct sensing ^16,17^ due to the longer emission wavelength of Lz1105. Despite non-ballistic photons reaching the detector at depth, a sufficient number of sub-apertures (n>50) retain adequate spot SNR to support reliable wavefront reconstruction down to 1.1 mm. Wavefront amplitude quantification across the column (**Fig. 2b**) revealed that aberrations remain relatively low, *≲* 1 µm peak-to-valey (<124 nm RMS), within the upper 500 µm of the cortex before rising cumulatively with depth, reaching ~8.7 µm peak-to-valey (~0.8 µm RMS) at 1mm inside the brain. These measurements underscore the importance of aberration correction in deep 3P microscopy, where optical distortions accumulate along extended tissue paths.

In the superficial cortical layers, low tissue attenuation and scattering provide a high guide-star photon budget, keeping sensor exposure times short (~3 s). At greater depths (*z* > 800 µm), however, maintaining a comparable sub-aperture SNR distribution across a full-field scan without exceeding safe excitation power limits for photodamage (50 mW @ 1700 nm) requires extending the exposure time to ~52 s. To avoid such prolonged acquisitions, we implemented a vessel-targeted wavefront sensing approach in our pipeline (**Fig. S2a**). By restricting the scan to regions of interest (ROIs) localized within blood vessels, identified from the simultaneous THG map, we maximize guide-star excitation while preventing background and detector noise accumulation over vessel-free tissue. This strategy reduces the required exposure time more than 16-fold, from ~52 s down to ~3 s, while preserving comparable sub-aperture SNR distributions (**Fig. S2a**). Further reducing the exposure time still yields identifiable spots but leaves too few sub-apertures above the SNR threshold for reliable reconstruction (**Fig. S2a**,**b**).

We next applied the reconstructed wavefront corrections to the 1300 nm excitation beam for AO 3PEF imaging in *Thy1*::GFP mice. Full AO correction substantially improved image quality compared with system aberration correction alone, yielding 3- to 8-fold intensity enhancements across both the cortex and hippocampus down to a depth of 1107 µm (**Fig. 3a,b** and **Fig. S3a**,**b**). Resolution gains were evident in details of fine structures within the images across both the lateral and axial dimensions, with the axial profile recovering near-diffraction-limited performance (**Fig. 3a-iii**). Comparable signal enhancements were also achieved in label-free THG images of cortical blood vessels at 790 µm depth (**Fig. S3c**) and myelinated axon fibers within the corpus callosum at *z* = 895 µm (**Fig. S3d**). Consistent with these spatial improvements, spatial frequency power spectral analysis confirmed consistent signal enhancement after full AO correction in both the cortex and hippocampus relative to system only correction (**Fig. 3c**).

**Fig. 3.**
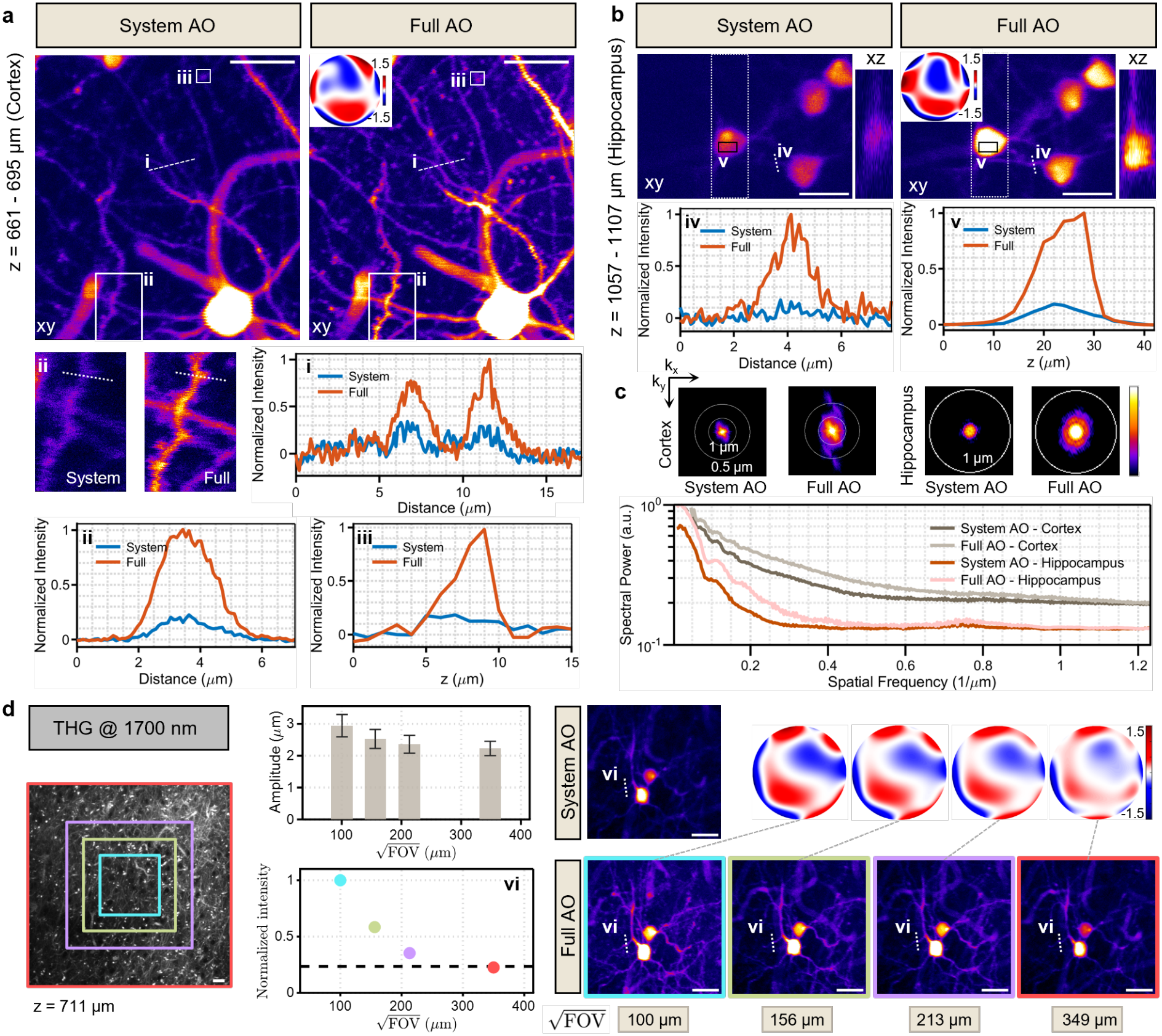
In vivo direct AO 3P imaging performance across cortical and hippocampal depths and isoplanatic patch characterization. **a**, MIPs of GFP-expressing neurons in the visual cortex (z = 661–695 µm; 1300 nm excitation) acquired with system aberration correction only (System AO, left) and with full sample aberration correction (Full AO, right; inset shows the reconstructed wavefront). Middle left, magnified views of the boxed dendritic segment (**ii**) comparing System AO and Full AO. Line-intensity profiles normalized to the Full AO peak demonstrate enhanced signal and contrast along lateral (i, ii) and axial (iii) profiles across fine dendritic structures such as spines. **b**, Lateral (x–y) and axial (x–z, MIP across the dashed rectangular region) views of GFP-labeled hippocampal CA1 pyramidal somata at z = 1057-1107 µm under System AO (left) and Full AO (right; inset shows the reconstructed wavefront). Bottom, normalized intensity profiles across a basal dendrite (**iv**, lateral dashed line) and through a neuronal soma (**v**, axial boxed region). **c**, Spatial-frequency analysis of the cortical and hippocampal volumes shown in **a** and **b**. Top, two-dimensional Fourier power spectra (kx–ky; concentric rings indicate spatial periods of 1 µm and 0.5 µm). Bottom, radially averaged spectral power as a function of spatial frequency, confirming recovery of higher spatial frequencies under Full AO at both depths. **d**, Isoplanatic FOV characterization at z = 711 µm. Left, THG image acquired at 1700 nm showing scanning regions corresponding to square FOV side lengths (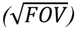) of 100 µm (cyan), 156 µm (green), 213 µm (purple), and 349 µm (red). Top center, peak-to-valley wavefront amplitude (error bar is amplitude RMS) and reconstructed wavefront maps (top right) measured across each guide-star scanning FOV. Right and bottom center, corresponding cortical GFP images (x–y MIPs) and normalized peaks on the lateral intensity profile across a dendritic process (**vi**, dashed line represents system AO maximum signal) comparing System AO with Full AO corrections derived from each scanning FOV. Scale bars, 20 µm (**a, b, d**). Amplitude of wavefront maps in µm.

We then evaluated how wavefront correction performance scales across fields of view (FOVs) larger than the presumed ~100 × 100 µm^2^ isoplanatic patch suggested by Yao et al.^17^. Within a homogeneously vascularized region at *z* = 711 µm, we acquired wavefront measurements across four square scan areas spanning 100 × 100, 156 × 156, 213 × 213, and 349 × 349 µm^2^. The results show that the measured wavefront amplitude decreases monotonically as the scanned FOV increases (**Fig. 3d**, top, see **Fig.S4** for individual Zernike mode analysis). Applying each resulting correction to a pair of neuronal somas at the center of the FOV and comparing against system aberration correction alone revealed that the smallest scan area (100 × 100 µm^2^) yielded the highest signal enhancement (**Fig. 3d**, right images and bottom graph). Corrections derived from the 156 × 156 µm^2^ and 213 × 213 µm^2^ scans still improved image quality, with the enhancement factor decreasing systematically with scan size. By contrast, the image and intensity profile obtained with the 349 × 349 µm^2^ correction were virtually indistinguishable from system-only correction, establishing this scale as the upper limit of our method. Together, these results indicate that the lateral highest AO improvement is achieved with wavefront measurements extending over 100 × 100 µm^2^ at this depth, although single-shot correction remains effective across moderately larger areas (< 350 x 350 µm^2^). In the axial dimension,we observed that a single wavefront measurement at plane *z*_*p*_ yielded comparable image improvements across structures spanning *z*_*p*_ − 50 µm to *z*_*p*_ + 100 µm, indicating an axial isoplanatic extent exceeding 150 µm, consistent with earlier reports^10^.

In summary, we developed a NIR-shifted direct AO architecture based on a custom SHWS equipped with a cooled InGaAs camera and paired with intravascular NIR guide star dye and THG-guided, vessel-targeted scanning. This system extends direct wavefront sensing to deep 3P microscopy, enabling fast, *in vivo* aberration measurements down to 1.1 mm in the mouse brain, surpassing the ~800 µm scattering ceiling of previous, visible range based methods. By combining reduced return-path scattering with vessel-targeted scanning, our approach allows wavefront measurements as fast as ~3 s, roughly tenfold faster than both recent deep 2P direct-sensing implementations ^16^ and iterative 3P sensorless AO methods ^10,11^ while consistently delivering 3- to 8-fold signal enhancements in both the cortex and hippocampus. Currently, the primary limitation of our strategy is the fluorescence brightness of available NIR organic dyes, which constrains SHWS SNR and requires balancing exposure time against safe excitation power thresholds at large depths. Developing brighter, water-soluble, and biocompatible NIR probes, such as NIR-emitting quantum dots, which offer orders-of-magnitude larger two-photon action cross-sections than organic dyes, should push direct wavefront sensing even faster and deeper into scattering tissues, matching the deepest 3P imaging demonstrations to date^5^.

## Methods

### Optical setup and 3P Microscope design

Our imaging system was driven by an optical parametric chirped-pulse amplification (OPCPA) laser source (White Dwarf, Class 5 Photonics) delivering two output beams at 1300 nm and 1700 nm at 1 MHz repetition rate. Independent optical paths controlled the excitation power, beam diameter, divergence, and group-delay dispersion for each wavelength (see **Fig. S5** and **Supplementary Table 1**). Excitation power at 1700 nm was regulated using a rotating half-wave plate paired with a polarizing beam splitter, whereas power at 1300 nm was controlled by an electro-optic modulator (EOM; 360-40-02-LTA-DRY, Conoptics) to provide rapid beam blanking at the field-of-view (FOV) scan edges and during galvanometer flyback. Dispersion pre-compensation was achieved using a custom-built chirped-mirror pulse compressor at 1300 nm and a 5-mm-thick ZnSe window at 1700 nm, yielding pulse durations at the sample plane of 43 fs and 60 fs (full-width at half-maximum, FWHM, assuming a Gaussian pulse profile), respectively. The two beams were combined via a dichroic mirror prior to entering a custom-built point-scanning microscope equipped with *x*-*y* galvanometric scanners.

Emitted fluorescence and harmonic signals were collected through a water-immersion objective (XLPLN25XWMP2, 25×, 1.05 NA, Olympus) mounted on a motorized axial (*z*) stage, while lateral sample positioning was controlled via motorized *x*-*y* translation stages (MP-285, Sutter Instrument). Two non-descanned detection channels were separated spectrally to capture: (1) third-harmonic generation (THG) excited at 1300 nm (emission at 433 nm) using a bandpass filter (FF01-432/36, Semrock) and a photomultiplier tube (PMT; H7422PA-40, Hamamatsu), and (2) GFP fluorescence or THG excited at 1700 nm (emission at 566 nm) using a bandpass filter (ET525/70m, Chroma) and a PMT (H10770PA-40 MOD, Hamamatsu). Signals from both PMTs were amplified using low-noise current amplifiers (DHPCA-100, Femto). Microscope control and data acquisition were managed through ScanImage (ScanImage Premium 2023.0.0, on MATLAB R2023b) running on a National Instruments PXIe platform comprising a PXIe-1073 chassis, a PXIe-7961 FPGA module, a FlexRIO digitizer adapter module (NI-5734; 120 MHz, 16-bit), and two X-series multifunction DAQ boards (NI PXIe-6341). A subset of 3P images at 1300 nm was acquired on an equivalent microscope configuration driven by a second optical parametric amplifier (OPA) source (Cronus-3P, Light Conversion) delivering a measured pulse duration of 56 fs (FWHM, Gaussian fit) at the sample plane.

### Adaptive optics path and wavefront sensing

The adaptive optics (AO) architecture comprised two principal components: a deformable mirror (DM97-15, Alpao) and a custom self-built near-infrared Shack–Hartmann wavefront sensor (SHWS; **Fig. S5**). The deformable mirror (DM) was positioned upstream of the microscope in a plane conjugated to the first galvanometric scanner (G1), following the dichroic mirror (Dic 1) that combined the 1300 nm and 1700 nm excitation paths. An optical delay line (DL) integrated into the relay telescope conjugating the deformable mirror and G1 allowed beam divergence to be adjusted independently of pupil conjugation^17^. Placing the DM in this common path enabled system aberrations to be characterized and corrected independently for each excitation wavelength. A 4*f* relay telescope conjugated G1 to the second galvanometric scanner (G2), which was in turn conjugated to the back focal plane of the objective lens via the scan and tube lenses. Descanned two-photon fluorescence emitted by the intravascular guide star traveled back along the scanning path and was separated toward the SHWS by a second dichroic mirror (Dic 2). Finally, a relay telescope conjugated G1 onto the microlens array of the wavefront sensor.

The microlens array was mounted on a six-axis stage (K6XS, Thorlabs) mounted on a supplementary translation stage on the axial direction to precisely align its three-dimensional position, tip/tilt angles, and in-plane rotation, while the InGaAs camera sensor was positioned at the focal plane of the microlens array. The assembled SHWS (microlens array and camera) was mounted on a translation stage to ensure accurate axial conjugation of the microlens array to the deformable mirror and the back focal plane of the objective lens.

### System calibration and wavefront reconstruction algorithms

Wavefront sensing and AO control were implemented by adapting the codebase from Refs. ^16,17^ to accommodate our InGaAs camera, 1 MHz laser repetition rate, and updated software environment (MATLAB R2023b and ScanImage Premium 2023.0.0).

#### Sensorless aberration calibration

The gradient-descent sensorless optimization routine described in Refs. ^16,17^ proved prohibitively slow when transferred from 80 MHz to our 1 MHz laser source. Consequently, system aberrations (arising from the microscope optics and cranial window coverglass) were characterized independently for each excitation beam (1300 and 1700 nm) using the modal sensorless optimization algorithm (up to 30 Zernike modes) adapted from Ref.^10^.

#### Direct wavefront sensing

To integrate the InGaAs detector into the existing acquisition pipeline, we wrapped the frame-grabber application programming interface (API) into custom MATLAB routines and built high-level camera abstraction functions that replaced the original detector calls. We also updated the user interface to include our camera’s specific acquisition parameters and configured external hardware triggering from ScanImage. This synchronization locked camera exposure to galvanometric scanning for both full-field and vessel-targeted region-of-interest (ROI) acquisitions, ensuring that the detector exposure window matched the active scan duration.

#### NIR guide star dye characterization

We verified the suitability of Lz1105 as a guide star for our system architecture by confirming its two-photon excitability at 1,700 nm (**Fig. S1e**). Specifically, Lz1105 exhibited a quadratic power-law dependence and intrinsic optical sectioning when the excitation focus was translated axially above or below a dye-filled well. Furthermore, under 1300 nm excitation, Lz1105 underwent three-photon excitation (cubic power-law dependence; **Fig. S1e**) and emitted visible green fluorescence, resulting in simultaneous vascular labeling within the GFP detection channel.

#### Calibration of the direct-AO module

System calibration followed the protocol of Ref. ^17^, adapted to our three-photon configuration and NIR detection path. System calibration required a bright, stable fluorescence source emitting near 1100 nm. Although neither water-soluble nor biocompatible, and therefore unsuitable for *in vivo* experiments, NIR-emitting *CuInSe*_2_/*ZnS* core-shell quantum dots dispersed in decane served as an ideal calibration source. **Fig. S1b** shows the emission spectrum centered near 1100 nm, and **Fig. S1d** demonstrates 2P excitability at 1700 nm along with substantially higher brightness than Lz1105, although a direct quantitative comparison was non-trivial as original absolute concentrations were unavailable.

#### SNR and tolerance threshold definition

Our setup allowed for 150 sub-apertures within the pupil. For each sub-aperture in the Shack-Hartmann spot pattern, the signal-to-noise ratio (SNR) was defined as:

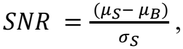

Here, *S* denotes the central spot sub-region within a sub-aperture localized via cross-correlation, *B* denotes the complementary background sub-region within the same sub-aperture, and *µ* and *σ* represent the mean and standard deviation of pixel intensities within each respective sub-region. During modal wavefront reconstruction, individual sub-apertures were weighted^17^ according to:

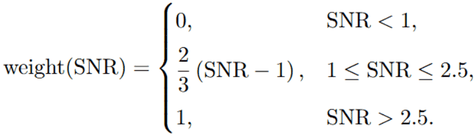

Although wavefront corrections were applied using the first 30 Zernike modes, a measurement was accepted for reconstruction only if at least 50 sub-apertures (from the 150 available in our calibration) exceeded an SNR threshold of 1 (SNR>1).

Except for the isoplanatic patch analysis (**Fig. 3d**), all the measured wavefronts were obtained by scanning a FOV limited to 100 μm x 100 μm (fully or targeting specific vascular regions, see **Fig. S2**).

### NIR guide star synthesis

**Lz1105:** The near-infrared organic dye Lz1105^18^ was synthesized at EMBL’s chemical core facility following an adjusted protocol described previously^19^. Optical characterization of Lz1105 is shown in **Fig. S1b**,**d**.

**CuInSe2/ZnS:** QDs were synthesized and kindly provided by the team of Céline Roux-Byl and Thomas Pons at LPEM, ESPCI. A volume of 10 μL was then prepared between a microscope slide and a cover glass. See **Fig. S1b**,**d** for optical characterization.

### Animals, chronic cranial window surgery, in vivo imaging procedures and ethics

All animal procedures were approved by EMBL’s committee for animal welfare and institutional animal care and use (licenses 22-004_HD_RP, 26-007_HD_RP, 26-008_HD_RP) and were conducted in accordance with Directive 2010/63/EU of the European Parliament and of the Council on the protection of animals used for scientific purposes. Thy1::GFP female and male mice were bred in our animal facility and maintained in groups of 1–5 per cage in individually ventilated racks using Makrolon type 2L or 3H cages under controlled environmental conditions (ambient room temperature, 50% relative humidity, and a 12-h light/12-h dark cycle), with food and water provided *ad libitum*. At 7–8 weeks old, anesthesia was induced via intraperitoneal injection. After subcutaneous scalp injection of 1% xylocaine (AstraZeneca), the animal was positioned in a stereotaxic apparatus, and the dorsal skull was exposed by excising the overlying scalp and periosteum. Using a dental drill, a 4-mm circular craniotomy was performed over the visual cortex (centered 2.5 mm posterior and 2.5 mm lateral to bregma), taking care to leave the dura mater intact and prevent bleeding. The exposed brain surface was moistened with sterile saline and covered with an ethanol-sterilized (70%) 4-mm round glass coverslip (#1 thickness, 130–160 µm). The window perimeter was secured to the skull with cyanoacrylate adhesive and dental acrylic (Cyano Fast, Hager & Werken; Paladur, Kulzer), which was also used to seal the surrounding skin margin and to attach a custom metal headbar for immobilization during imaging in the microscope. Following implantation, the analgesic Metacam (Boehringer Ingelheim; 0.1 mg ml^−1^) delivered at 10 µl g^−1^ body weight was administered subcutaneously. After surgery, animals were housed individually and allowed a minimum 3-week recovery period to ensure full resolution of post-surgical inflammation before imaging.

Prior to imaging, mice were anesthetized with 5% isoflurane in oxygen. Immediately following induction, the guide star Lz1105 (1 mg per 100 µl in sterile saline) was administered via retro-orbital injection at a dose of 50 µl per 10 g body weight. Each animal was then positioned under the microscope objective on a heated pad and fitted with a nose cone delivering anesthesia maintaining isoflurane (1-2% in oxygen). Respiration rate and electrocardiogram (ECG) signals were monitored continuously with a physiological monitoring system (Harvard apparatus) throughout each imaging session, each of which did not exceed 4 hours. The total number of animals used for this work is n = 5 different mice. Average excitation power at the sample plane was maintained below established linear thermal damage thresholds (100 mW at 1300 nm and 50 mW at 1700 nm)^3,20^, and no nonlinear tissue photodamage was observed.

## Image processing and analysis

All the images presented in this work are raw data. In some cases images were processed with FIJI to perform maximum intensity projections (MIP) and in some cases of strong sample movement, the images were registered by rigid body transformation using StackReg^21^ (FIJI plugin).

## Data availability

The main datasets generated and/or analyzed during this study will be made available upon publication.

## Contributions

R.P. conceived and supervised the project. J.F.O. and R.P. designed the experiments. J.F.O. designed and built the optical setup and the SHWS. S.H. developed the control functions and camera abstraction layer for the InGaAs detector, and S.H. and J.F.O. integrated the sensor into the acquisition pipeline. J.F.O. adapted the AO algorithms, calibrated the system for both sensorless and direct AO, performed the chronic cranial window surgeries and animal handling, acquired the *in vivo* imaging data, and carried out data processing and analysis. R.P. and J.F.O. wrote the manuscript, with input from all authors.

## Acknowledgments

We thank EMBL Scientific Instrumentation Workshops for help with building and optimizing the microscope; EMBL IT services for their support; EMBL Chemical Core Facility for Lz1105 synthesis and assistance; EMBL Laboratory Animal Resources for training and support with animal procedures, care and breeding; EMBL Health and Safety office for chemical and drug management. We further thank Céline Roux-Byl, Thomas Pons, Béatrice Jeffries and Julie Legrand for providing NIR quantum dots used for alignment and calibration of the AO module in this work, and advice on excitation and sample mounting; Laurent Bourdieu, Alexandra Fragola, Fabrice Harms, Thomas Pons, Antoine Hubert, Sam P. X. Davis and Carlo Bevilacqua for fruitful discussions on optics and wavefront sensing; Juan C. Boffi, Gretel B. Kamm and Lotte Hofmann for training and advice on mice surgery and in vivo imaging; Alice Guillaume-Manca and Lotte Hofmann for training and advice on retro-orbital injections; Markus Körbel for assistance with test sample preparations. We thank LightConversion for providing a demo of the Cronus3P laser. This project has received funding from the European Union’s Horizon 2020 research and innovation programme under the Marie Skłodowska-Curie grant agreement N.945405 as part of JFO’s ARISE fellowship. R.P. acknowledges support from the Chan Zuckerberg Initiative (Deep Tissue Imaging grant no. 2024-337799). This work was supported by the European Molecular Biology Laboratory.

