## Supplementary Information for "NIR-based direct wavefront sensing adaptive optics for deep tissue three-photon microscopy"

Correspondence should be addressed to R.P. (prevedel@embl.de).

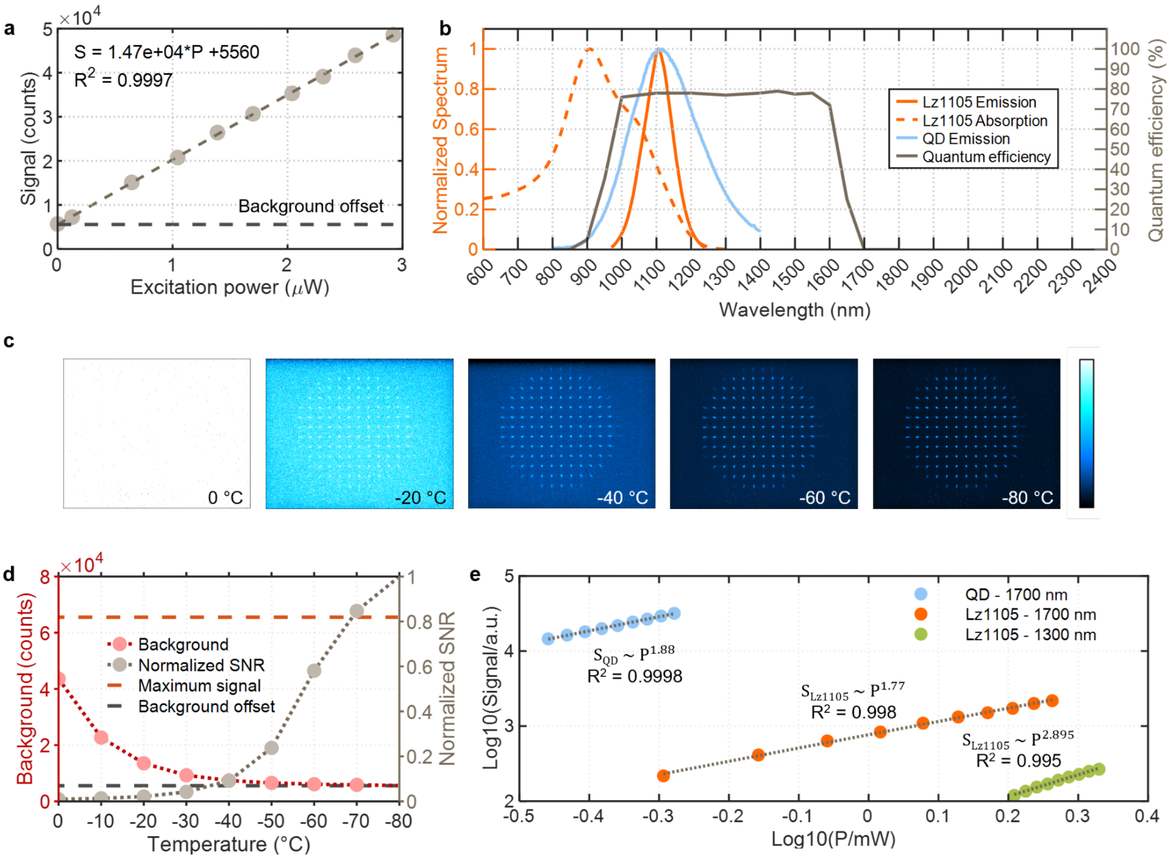


***Fig. S1. InGaAs camera and guide-star characterization.*** ***a***, *Linearity characterization: signal response of the InGaAs camera as a function of incident illumination power from a continuous-wave laser emitting at 1060 nm. The camera response is highly linear (*$R^2 = 0.9997$*) and exhibits a dark background offset of 5560 counts.* ***b***, *Normalized linear absorption (dashed orange line, measured) and emission (solid orange line, data from ref.*[18]*) spectra of Lz1105, normalized emission spectrum of near-infrared* $CuInSe_2/ZnS$ *quantum dots used for alignment and calibration of the AO module (QDs; solid blue line, measured), and quantum efficiency curve of the InGaAs camera sensor (solid gray line, right axis), showing that the guide-star emission peak aligns with the spectral region of peak sensor quantum efficiency.* ***c***, *Representative SHWS spot patterns acquired at sensor temperatures from 0 °C to −80 °C under constant illumination and exposure time (1.64 s), illustrating how deep cooling suppresses thermal dark noise and consequently increases dynamic range.* ***d***, *Background counts (red circles, left axis) and corresponding normalized signal-to-noise ratio (SNR; gray circles, right axis) as a function of InGaAs camera sensor temperature. Horizontal dashed lines denote the sensor saturation/maximum signal level (orange) and baseline background offset (dark gray).* ***e***, *Power-dependence measurements verifying 2P excitation of Lz1105 at 1700 nm (orange; power-law slope, 1.77), 3P excitation of Lz1105 at 1300 nm (green; power-law slope, 2.90), and 2P excitation of* $CuInSe_2/ZnS$ *QDs in decane at 1700 nm (blue; power-law slope, 1.88), with the QDs exhibiting an orders-of-magnitude brighter signal.*

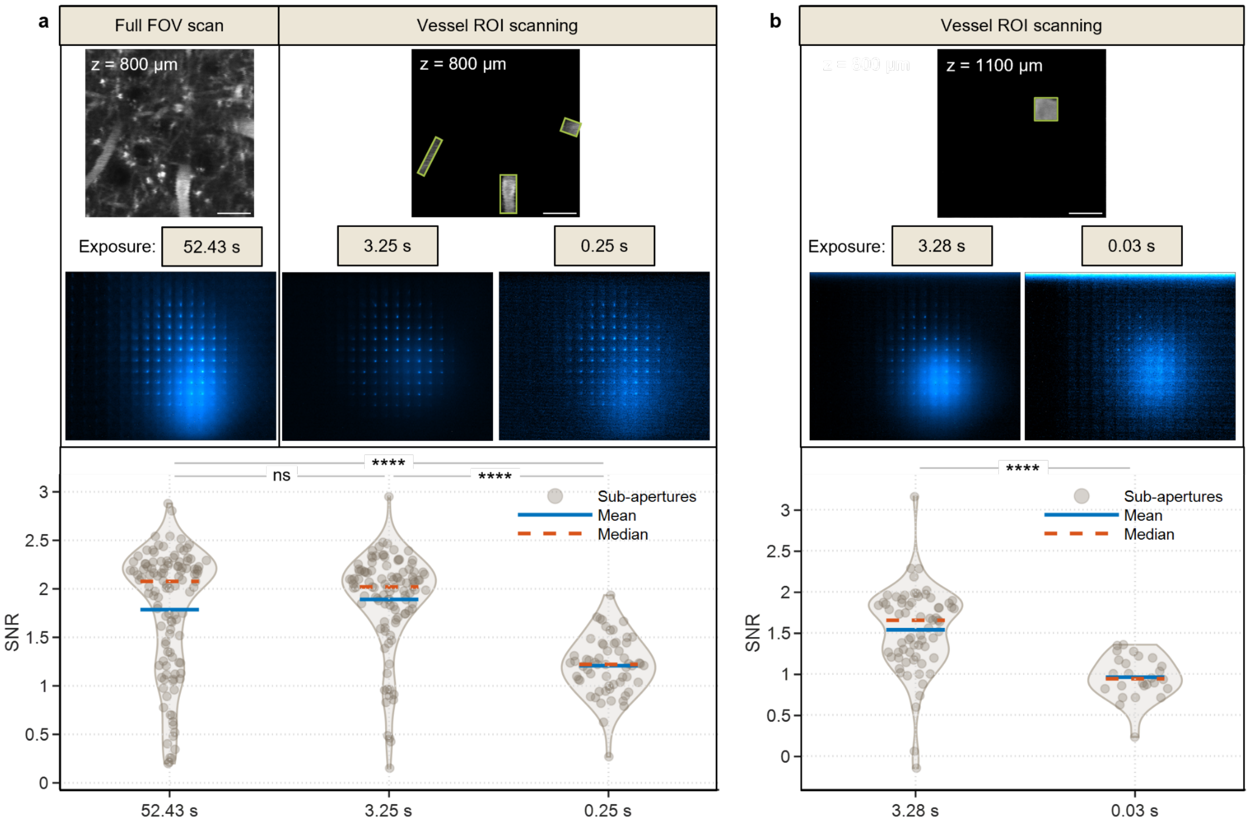


***Fig. S2. Scanning strategies for fast wavefront measurement.*** ***a**, Wavefront measurement strategy comparisons at $z = 800$ μm. Top, 1700 nm THG vascular images illustrating full field-of-view (FOV) scanning (left) versus targeted vessel region-of-interest (ROI) scanning (right; green rectangles indicate selected vascular ROIs). Middle, corresponding SHWS spot patterns. Full FOV scanning yields a sufficiently high signal-to-noise ratio (SNR) across sub-apertures but requires an exposure time of 52.43 s (left). Restricting scanning to vessel-containing ROIs achieves a comparable SNR distribution (no significant difference, ns) with a ~16-fold reduction in exposure time (3.25 s, center). Further reducing the exposure time to 0.25 s (right) still permits spot detection but shifts the sub-aperture SNR distribution toward significantly lower values. Bottom, violin plots showing sub-aperture SNR distributions (gray circles, individual sub-apertures). **b**, Vessel ROI wavefront measurement at $z = 1,100$ μm (top, 1700 nm THG image showing the scanned vascular ROI in green; middle, SHWS spot patterns; bottom, sub-aperture SNR violin plots). Reducing the exposure time from 3.28 s to 0.03 s significantly shifts the SNR distribution toward values too low for reliable wavefront reconstruction. Statistical comparisons in **a** and **b** were performed using two-sided paired Wilcoxon signed-rank tests (ns, not significant; ****, $P < 0.0001$, number of sub-apertures in the paired test is $n = 100$, 58 and 59 for left-middle, left-right and middle-right in **a** and 25 in **b**). Scale bars, 20 μm.*

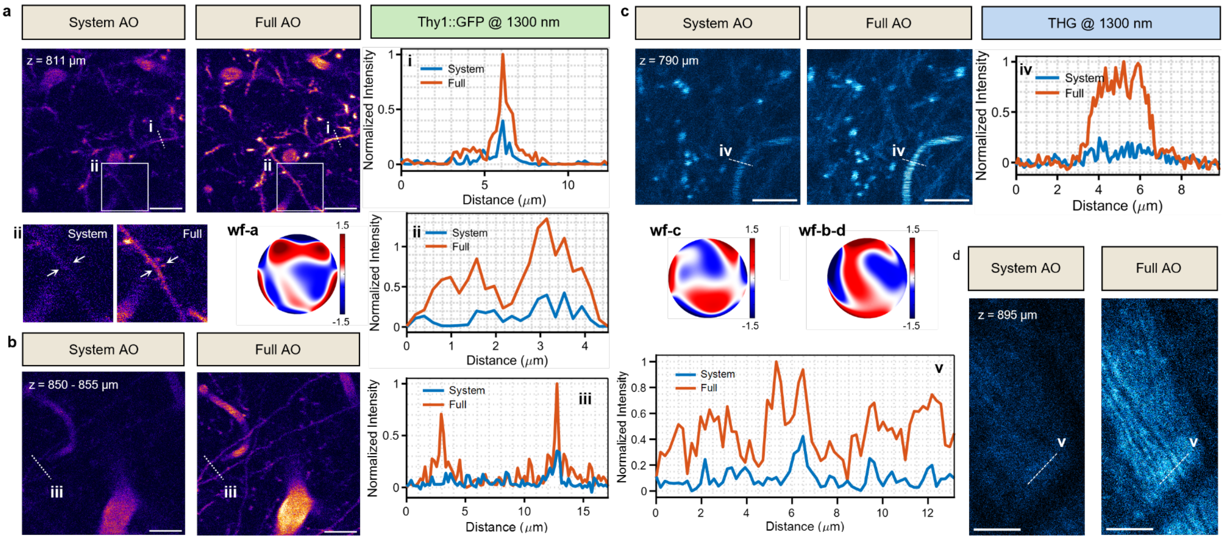


***Fig. S3. Deep-tissue 3PEF and THG signal enhancement with full AO correction in vivo (1300 nm excitation).*** ***a***, *3P fluorescence images of Thy1::GFP-expressing neurons in the deep visual cortex (z = 811 µm; Thy1-GFP mouse, 1,300 nm excitation) acquired with system aberration correction alone (System AO, left) and with full sample aberration correction (Full AO, center). Bottom left, magnified views of the boxed dendritic segment (**ii**) highlighting fine dendritic spines (white arrows) resolved under Full AO that are indistinct under System AO. Right, normalized lateral intensity profiles across fine dendritic structures (**i**, **ii**), showing substantial signal and contrast recovery.* ***b***, *MIP of deep-cortical/subcortical images of long GFP-labeled axon fibers and blood vessels (z = 850–855 µm) under System AO (left) and Full AO (center), with normalized lateral intensity profiles (**iii**, dashed line; right).* ***c***, *THG images at z = 790 µm under System AO (left) and Full AO (center). Right, normalized lateral intensity profiles across a blood vessel (**iv**, dashed line) demonstrating enhanced THG signal and edge sharpness under Full AO.* ***d***, *THG images of myelinated axonal bundles in the corpus callosum (z = 895 µm) under System AO (left) and Full AO (right). Bottom left, normalized lateral intensity profiles across myelinated fibers (**v**, dashed line) showing improved fiber contrast and signal intensity with Full AO correction. Scale bars, 20 µm. Wavefront reconstruction from left to right corresponds to corrections applied to image acquisition in a, c and b-d panels, respectively. Amplitude is in µm.*

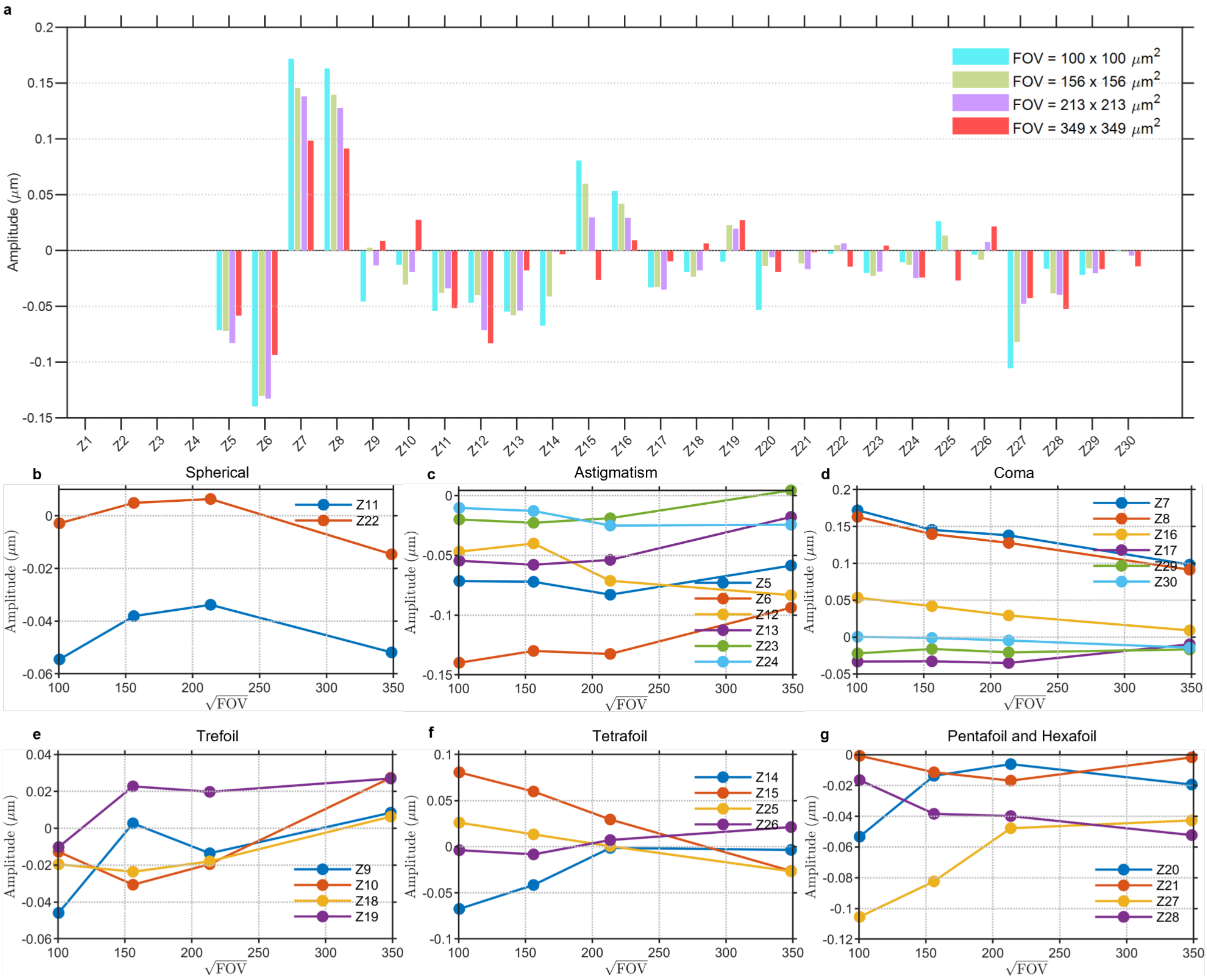


***Fig. S4. Zernike mode decomposition across guide-star scanning fields of view (FOVs). a**, Reconstructed Zernike mode amplitudes measured at $z = 711$ μm (corresponding to the isoplanatic patch characterization in Fig. 3d) across four square FOV side lengths ($\sqrt{FOV}$) of 100 μm (cyan), 156 μm (green), 213 μm (purple), and 349 μm (red). Low-order modes ($Z_1 - Z_4$; piston, tip, tilt, and defocus) were excluded from aberration reconstruction and set to zero. **b–g**, Individual Zernike mode amplitudes as a function of square FOV side length ($\sqrt{FOV}$, μm), grouped by aberration family: spherical aberration (**b**; primary $Z_{11}$ and secondary $Z_{22}$), astigmatism (**c**; primary $Z_5 - Z_6$, secondary $Z_{12} - Z_{13}$, and tertiary $Z_{23} - Z_{24}$), coma (**d**; primary $Z_7 - Z_8$, secondary $Z_{16} - Z_{17}$, and tertiary $Z_{29} - Z_{30}$), trefoil (**e**; primary $Z_9 - Z_{10}$ and secondary $Z_{18} - Z_{19}$), tetrafoil (**f**; primary $Z_{14} - Z_{15}$ and secondary $Z_{25} - Z_{26}$), and higher-order azimuthal modes (**g**; pentafoil $Z_{20} - Z_{21}$ and hexafoil $Z_{27} - Z_{28}$). In addition to an overall decrease in aberration amplitude resulting from spatial averaging over a larger tissue area, spherical aberration, astigmatism, and primary coma display consistent trends with increasing scanning FOV.*

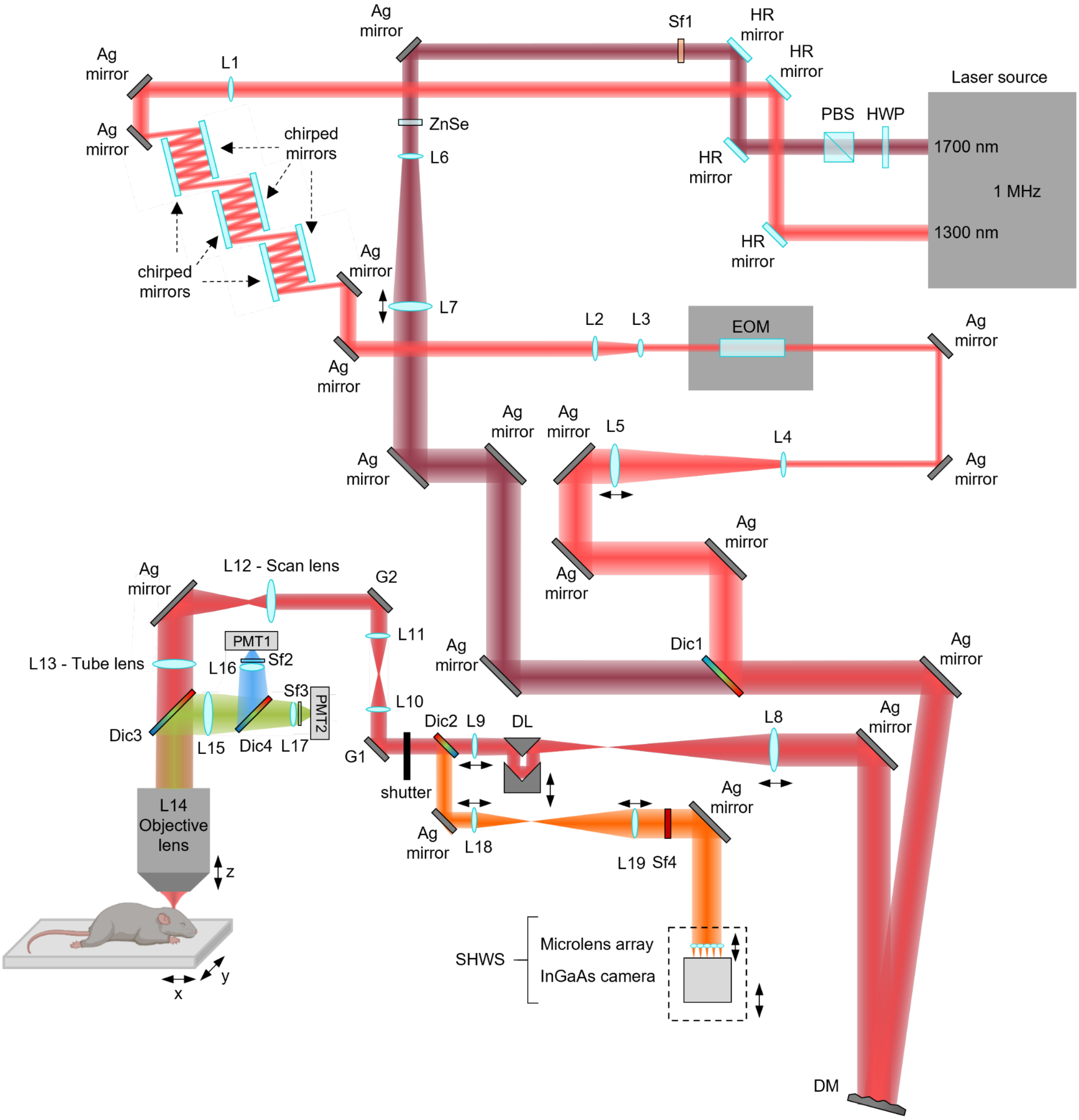


***Fig. S5. Optical layout of the adaptive optics three-photon (AO-3P) microscope.*** *All reference numbers are listed in Table S1. HWP: Half-wave plate, PBS: Polarising beam splitter, HR mirror: High reflectance mirror, Ag mirror: Silver mirror, ZnSe: 5 mm ZnSe window, EOM: Electro-optical modulator, DM: deformable mirror, DL: optical delay line, G1 and G2: galvanometric scanner mirrors, PMT: photomultiplier tube, SHWS: Shack-Hartmann wavefront sensor, L: Lens, Dic: dichroic mirror, Sf: spectral filter. Double-headed arrows indicate translatable optical elements and sample stages. The figure is not to scale.*

| Name in Figure S5 | Description | Source |
|---|---|---|
| **OPCPA laser source** | White Dwarf | Class5 |
| **OPA laser source** | Cronus 3P | Light Conversion |
| **HWP** | Half-wave plate – AHWP10M-1600 | Thorlabs |
| **PBS** | Polarising Beamsplitter – PBS104 | Thorlabs |
| **HR mirror** | High reflectance (>99.9%) mirrors @1200-1400 or @1545-1825 nm | Class5 |
| **Ag mirror** | Silver mirrors – PF10-03-P01 and PF20-03-P01 | Class5 |
| **ZnSe** | 5 mm ZnSe window – WG71050-D | Thorlabs |
| **Chirped mirrors** | HR (>99.8%) @1200-1400 nm; 5ºp GDD opt. GDD comp 460 $fs^2$ | Class5 |
| **EOM** | Electro-optic modulator – 360-40-02-LTA-DRY | Conoptics |
| **DM** | Deformable mirror – DM97-15 | Alpao |
| **DL** | Delay line – HRS1015-P01 and MRA25-P01 | Thorlabs |
| **Shutter** | SH05 | Thorlabs |
| **G1 and G2** | Galvo scanners – GVS002 | Thorlabs |
| **PMT1** | Photomultiplier tube – H7422PA-40 + Amplifier – DHPCA-100 | Hamamatsu<br>Femto |
| **PMT2** | Photomultiplier tube – H10770PA-40 + Amplifier – DHPCA-100 | Hamamatsu<br>Femto |
| **Microlens array** | 20x20 lenses, 0.5 mm pitch, f = 22.26 mm – #18-00197 | Suss Microoptics |
| **InGaAs camera** | Ninox 640 SU; 640 x 512 pixels; 15µm x 15µm pitch; <300 $e^-$/pixel/s @-80ºC | Raptor Photonics |
| **Frame Grabber** | EPIX EB1 | Raptor Photonics |
| **L1** | f = 1000 mm – LA1464-C-ML | Thorlabs |
| **L2** | f = 100 mm – AC254-100-C-ML | Thorlabs |
| **L3** | f = -50 mm – LC1715-C-ML | Thorlabs |
| **L4** | f = -25 mm – LD2297-C | Thorlabs |
| **L5** | f = 300 mm – AC508-300-C-ML | Thorlabs |
| **L6** | f = -25 mm – LD2297-C | Thorlabs |
| **L7** | f = 200 mm – AC508-200-C-ML | Thorlabs |
| **L8** | f = 400 mm – AC508-400-C-ML | Thorlabs |
| **L9** | f = 125 mm – AC254-125-C-ML | Thorlabs |
| **L10** | $f_1$ = 1000 mm – LE4950<br>$f_2$ = 75 mm - #22-493 | Thorlabs<br>Edmund Optics |
| **L11** | $f_1$ = 75 mm - #22-493<br>$f_2$ = 1000 mm – LE4950 | Edmund Optics<br>Thorlabs |
| **L12 – Scan lens** | $f_1$ = 100 mm - #43-317<br>$f_2$ = 100 mm - #43-317 | Edmund Optics<br>Edmund Optics |
| **L13 – Tube lens** | f = 200 mm – TL200-2P2 | Thorlabs |
| **L14 – Objective lens** | f = 7.2 mm – XLPLN25XWMP2 | Olympus |
| **L15** | f = 100 mm - #49-284 | Edmund Optics |
| **L16 and L17** | f = 28.5 mm – Aspheric Condenser Lens, 32.5 mm diameter, 400-700 nm | Newport |
| **L18** | f = 150 mm – AC254-150-C-ML | Thorlabs |
| **L19** | f = 250 mm – AC254-250-C-ML | Thorlabs |
| **Dic1** | Dichroic mirror – DMLP1500R | Thorlabs |
| **Dic2** | Dichroic mirror – 1700nm excitation – FF1441-Di01-25x36<br>Dichroic mirror – 1300nm excitation – 1150LPXRXT-UF3 | Semrock<br>Chroma |
| **Dic3** | Dichroic mirror – T900lpxxrxt-UF2 | Chroma |
| **Dic4** | Dichroic mirror – T480lpxr | Chroma |
| **Sf1** | Spectral filtering of excitation – CT1200lp #397027 | Edmund Optics |
| **Sf2** | Spectral filter – FF01-432/36<br>Laser block – FF01-940/SP | Semrock<br>Semrock |
| **Sf3** | Spectral filter – ET 525/70<br>Laser block – ET700 SP_2P8_1450 | Chroma<br>Chroma |
| **Sf4** | Laser block – FF01-1326/SP-25<br>Laser block - #89676 | Semrock<br>Edmund Optics |

***Table S1. Description and references of optical and electronic components in the microscope setup.***
